# Spatial Organization of T-Tubule Membrane Order Marks Cardiac Maturation and Remodeling in Hypertensive Hearts

**DOI:** 10.64898/2026.12.18.775391

**Authors:** Takahisa Matsuzaki, Sho Nagase, Yota Nagai, Joichi Terashima, Yuga Yamada, Hiroshi Y. Yoshikawa, Yoshihiro Ujihara

## Abstract

Transverse tubules (T-tubules) in cardiomyocytes play important roles in cardiac homeostasis. However, how the biophysical properties of cell membranes change during cardiac maturation and under hypertensive conditions remains unknown. Here, by imaging membrane lipid ordering in cardiomyocytes and left ventricular tissues from rat hearts, we demonstrate that spatial heterogeneity in membrane-ordering dynamics shapes cardiac membrane architecture. Ordered T-tubule membranes serve as a biophysical hallmark of cardiac maturation and are stabilized by cholesterol enrichment. In contrast, spontaneously hypertensive hearts exhibit greater differences in membrane ordering between internal and external membranes than their normotensive genetic controls, accompanied by reduced cholesterol and elevated Bin1 levels. Collectively, our findings demonstrate that remodeling of membrane ordering and molecular composition underlies structural disorganization in hypertensive hearts, providing a biophysical basis for understanding T-tubule remodeling associated with hypertension.

**HIGHLIGHTS:**

- *Ex vivo* imaging of rat hearts reveals spatial heterogeneity in membrane ordering in cardiomyocytes.
- Ordered T-tubule membranes emerge as a biophysical hallmark of cardiac maturation.
- Cholesterol enrichment contributes to the integrity of mature T-tubule networks.
- Remodeling of membrane ordering and molecular composition accompanies structural disorganization in hypertensive hearts.

**GRAPHICAL ABSTRACT:** 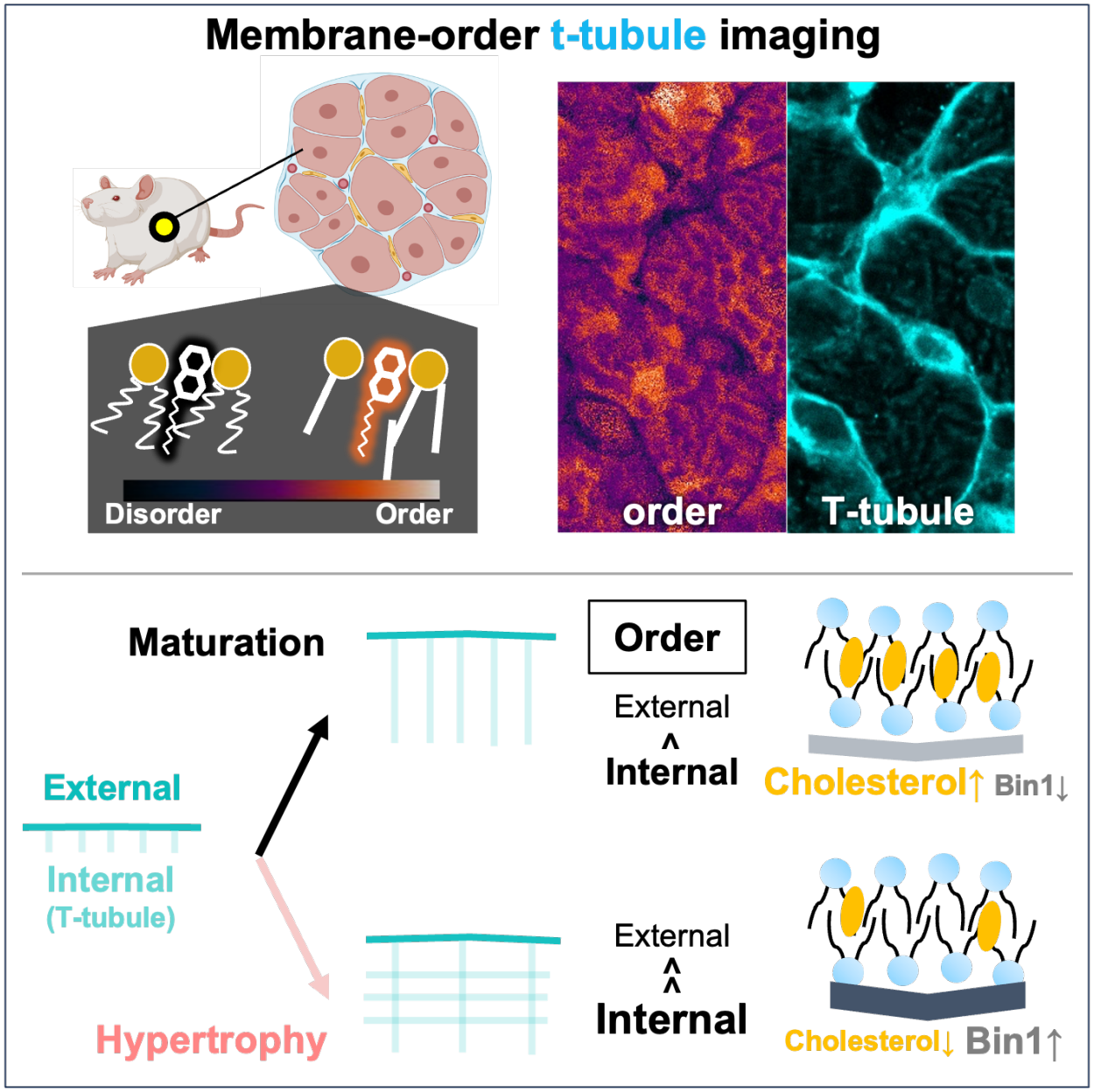

## INTRODUCTION

T-tubules, invaginations of the sarcolemma, undergo dynamic remodeling and have been widely reported to be structurally and functionally compromised in disease states.^1^ Previous studies have shown that disruption of cardiomyocyte membrane and intracellular organization contributes to muscular dystrophy-associated cardiomyopathy,^2^ whereas preservation of T-tubule integrity is associated with attenuation of pressure overload-induced cardiac remodeling.^3^ The T-tubule network undergoes progressive structural organization during cardiomyocyte maturation. Cardiac development is also accompanied by extensive metabolic remodeling^4^ and dynamic changes in membrane lipid composition^5^; however, how changes in the biophysical properties of cell membranes correlate with cardiac maturation remains unknown.

Fluorescence recovery after photobleaching (FRAP) is a widely used technique for determining the diffusion coefficient of fluorescent probes in living cell membranes. In an early study, Finch et al. evaluated the lateral diffusion of a lipid probe in the plasma membrane of isolated cardiomyocytes.^6^ Molecular diffusion within the lumen of the transverse-axial tubular system has also been investigated.^7^ More recently, we used FRAP to evaluate the apparent diffusional mobility of the FM4-64 membrane probe in isolated cardiomyocytes and found lower mobility in T-tubule membranes than in the surface sarcolemma. However, the spatial scale of FRAP measurements is limited to microscopic regions within isolated cells,^8^ and quantitative diffusion measurements in three-dimensional tissues remain challenging.^9^ Consequently, cell-wide maps of the spatial heterogeneity of membrane physical properties in cardiomyocytes remain unavailable. In contrast, fluorescence imaging using the environment-sensitive, lipophilic fluorescent probe 6-dodecanoyl-2-dimethylaminonaphthalene (Laurdan) enables visualization of the spatiotemporal distribution of membrane ordering in single cells.^10^ The research groups of Gaus and Gratton have combined membrane-ordering imaging with immunofluorescence, to visualize cholesterol-supported raft structures.^11,12^ We have extended these approaches to define membrane signatures that reflect early embryonic development^13^ and the metastatic potential of cancer cells.^14^ Laurdan has previously been applied to isolated mature cardiomyocytes, to visualize plasma membrane^15^ and mitochondrial membrane^16^ ordering. Agarwal et al. suggested the presence of microscopic lipid raft and non-raft domains in isolated adult ventricular cardiomyocytes.^17^ However, to the best of our knowledge, membrane ordering has not been systematically evaluated across different stages of cardiac tissue maturation. Furthermore, although the phospholipid biosynthesis pathway is regulated in cardiac homeostasis^18^ and in overloaded hearts,^19^ no previous studies have defined membrane-ordering signatures that reflect cardiac maturation and hypertrophy.

In this study, we performed membrane-ordering imaging of isolated cells and tissue sections obtained from the left ventricles of rat hearts. To identify membrane-ordering features associated with cardiac maturation, we systematically imaged isolated cardiomyocytes at different stages of maturation. We subsequently applied this approach to cardiac tissue sections at different maturation stages to define membrane-ordering signatures of cardiac maturation. To elucidate the molecular origins of membrane ordering, we combined Laurdan microscopy with fluorescent biomarkers targeting extracellular glycolipids, mitochondria, cholesterol, and Bin1 containing N-terminal BAR domains. Finally, to investigate changes associated with the progression of hypertension, we compared the spatial distribution of membrane ordering in cardiomyocytes from spontaneously hypertensive rats (SHRs) with that in cardiomyocytes from genetic controls.

## RESULTS

### 1. Ordered T-tubule membranes represent a biophysical hallmark of cardiac maturation

To identify membrane-ordering signatures of cardiac maturation, we first visualized isolated cardiomyocytes at different maturation stages. As schematically illustrated in **Figure 1A**, we isolated cardiomyocytes from the left ventricles of rat hearts using a Langendorff perfusion-based enzymatic digestion protocol. After fixing the cardiomyocytes with neutral-buffered formalin for 4 min, we stained them with the membrane-ordering probe Laurdan. Laurdan enables the generation of generalized polarization (GP) images, in which high GP values indicate ordered membranes, whereas low GP values indicate fluid membranes (see **Methods** for further details). **Figure 1B** shows representative transmission images (top), Laurdan fluorescence images (middle), and corresponding GP images (bottom) of cardiomyocytes at three maturation stages (7, 11, and 19 weeks of age). Low-magnification GP images encompassing the entire area of isolated cardiomyocytes did not reveal spatial heterogeneity in membrane ordering, but showed a gradual decrease in GP (i.e., membrane disordering) with cardiac maturation (**Figure 1C**). Staining with the membrane-specific fluorescent probe FM4-64 revealed fibrous structures (i.e., T-tubule-like structures), suggesting an increase in the proportion of T-tubule fibers oriented along the short axis of cardiomyocytes at a later maturation stage (19-week-old rats) (**Figure 1D**; statistical analysis: **Figure 1E**). Lipsett et al. reported that such cardiomyocyte substructures can be visualized in adult cardiomyocytes (8–10 weeks of age).^20^ Collectively, these findings demonstrate that membrane ordering precedes the increase in T-tubule formation. The projected area of cardiomyocytes increased monotonically across maturation stages (**Figure S1B**), suggesting an association between membrane disordering and cellular morphology. No significant changes were observed in cardiomyocytes at earlier maturation stages (1–2 weeks of age) (**Figure S1A**). To determine the origin of membrane disordering during cardiac maturation, we further visualized the fine internal structures of mature cardiomyocytes (11 weeks of age). We successfully visualized fibrous membranes exhibiting green fluorescence (i.e., ordered membranes) surrounded by larger, non-fibrous membranes exhibiting yellow fluorescence (i.e., disordered membranes) (**Figure 1F**). We quantitatively confirmed the presence of ordered fibrous membrane structures surrounded by disordered non-fibrous structures (GP profiles: **Figure 1G**, bottom; statistical analysis: **Figure 1H**). We also confirmed that cardiomyocytes at a later maturation stage exhibited ordered fibrous membranes (19 weeks of age; **Figure S1E, F**), whereas those at an earlier maturation stage did not (7 weeks of age; **Figure S1C, D**). These findings indicate that localized ordered fibrous membranes characterize postnatal cardiac maturation, although imaging of entire cardiomyocytes did not reveal spatial heterogeneity in membrane ordering.

**Figure 1.**
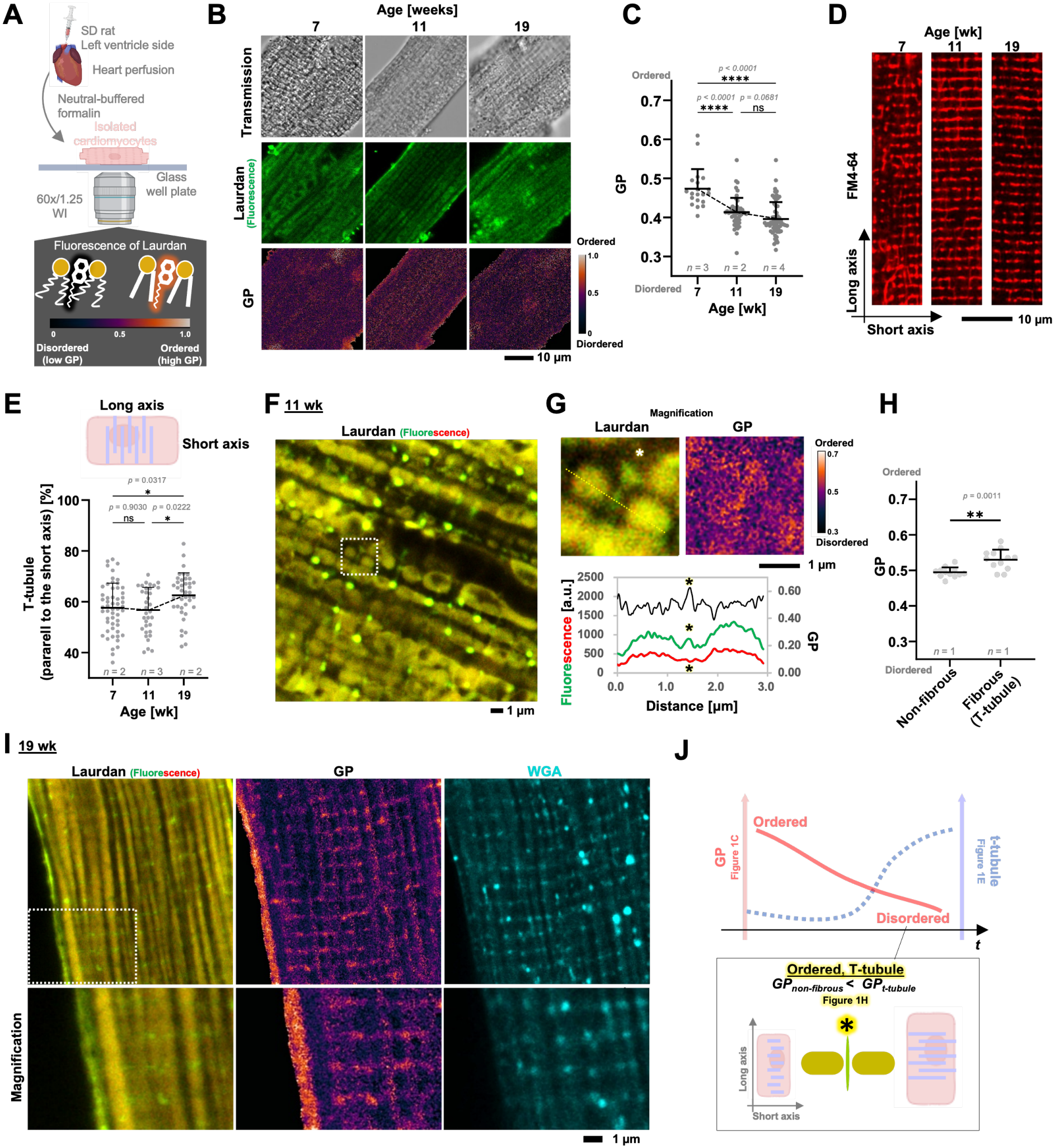
Ordered T-tubule membranes represent a biophysical hallmark of cardiac maturation. (A) Schematic illustrations of the procedure for isolating cardiomyocytes from rat hearts and the optical setup for Laurdan imaging (further details of the optical setup are provided in the Methods). Created with BioRender.com. (B, C) (B) Representative transmission images, Laurdan fluorescence images, and corresponding GP images of cardiomyocytes at three maturation stages (7-, 11-, and 19-week-old SD rats). (C) Corresponding statistical analysis of whole-cell GP images at the three maturation stages (additional maturation stages are shown in **Figure S1A**). (D, E) (D) Representative FM4-64 fluorescence images of cardiomyocytes at different maturation stages (7-, 11-, and 19-week-old SD rats). (E) Proportions of short-axis-oriented T-tubule components at different maturation stages. (F–H) (F) Higher-magnification Laurdan fluorescence images of cardiomyocytes (11-week-old SD rats). (G) Magnified images of the area outlined by the dotted square in (F). The corresponding GP images and intensity profiles in the bottom panel confirm the presence of ordered fibrous membrane structures exhibiting green fluorescence (indicated by an asterisk). (H) Corresponding statistical analysis of GP values in fibrous and non-fibrous regions. Cell schematics were created with BioRender.com. (I) Representative Laurdan fluorescence images, corresponding GP images, and WGA-FITC fluorescence images of mature cardiomyocytes (19-week-old SD rats). Areas outlined by dotted lines are shown at higher magnification. (J) Schematic summary of the findings. (Top) Lower-magnification images illustrate progressive membrane disordering accompanied by an increase in cell area during cardiac maturation. (Bottom) Higher-magnification images illustrate ordered, fibrous, T-tubule-like structures within cardiomyocytes. Error bars represent standard deviations, and the number of biological replicates (*n*) is indicated in the graphs. Statistical analyses were performed using an unpaired *t*-test for comparisons between two groups and one-way ANOVA followed by Tukey’s multiple comparison test for comparisons between more than three groups (ns, *p* > 0.05; \**p* < 0.05; \*\**p* < 0.01; \*\*\**p* < 0.001).

To elucidate the biomolecular origins of membrane ordering, we focused on T-tubule assemblies surrounded by mitochondrial membranes.^1^ To visualize T-tubules, we used fluorescently labeled wheat germ agglutinin (WGA) to label extracellular glycolipids (19 weeks of age; **Figures 1I** and **S1C–F**). We successfully demonstrated the spatial correspondence between ordered fibrous structures and WGA-positive regions in mature cardiomyocytes. We then used mitochondrial membrane-specific dyes to label mitochondrial membranes, thereby associating the non-fibrous, disordered structures in mature cardiomyocytes with mitochondria (**Figure S1G–I**). Collectively, we visualized ordered internal membranes (T-tubules) surrounded by disordered mitochondrial membranes (**Figure 1I**), suggesting that ordered fibrous membranes serve as a biophysical hallmark of cardiac maturation in isolated cardiomyocytes.

### 2. Ordered internal membranes were supported by cholesterol enrichment

We next investigated whether ordered internal membranes in cardiomyocytes could also serve as a biophysical hallmark of cardiac tissue maturation. **Figure 2A** schematically illustrates the preparation of frozen cardiac tissue sections without enzymatic treatment. Given the inherent heterogeneity of cardiac tissues, we acquired tiled Laurdan fluorescence images and corresponding GP images (1 × 10 areas) of the left ventricular free wall at different postnatal ages (**Figure 2B**). **Figure 2C** shows a gradual decrease in GP (i.e., cell membrane disordering) at later stages of cardiac maturation (11 and 19 weeks of age). No significant differences were observed in GP values (**Figure S2A**) or cardiac fiber cross-sectional areas (**Figure S2B, C**) at earlier maturation stages (1.2 and 1.4 weeks of age), suggesting that membrane disordering occurs later during maturation. **Figure 2D** shows representative Laurdan fluorescence images, corresponding GP images, and WGA fluorescence images of mature cardiac tissues (19 weeks of age). We categorized WGA fluorescence signals into high- and low-intensity signals, corresponding to the external and internal membranes, respectively. Interestingly, Laurdan fluorescence images revealed red fluorescence in the external membranes (i.e., disordered membranes), whereas the internal membranes exhibited yellow fluorescence (i.e., ordered membranes). The double peaks in the WGA fluorescence intensity and GP profiles overlapped, suggesting the presence of ordered T-tubule structures (**Figure 2E**). Magnified GP images of cardiac tissues at later maturation stages (11 and 19 weeks of age) revealed ordered internal membranes (**Figure 2F**; statistical analysis: **Figure 2G**). No discernible ordered fibrous membranes were observed within cardiomyocytes at earlier maturation stages (**Figure S2D, E**).

**Figure 2.**
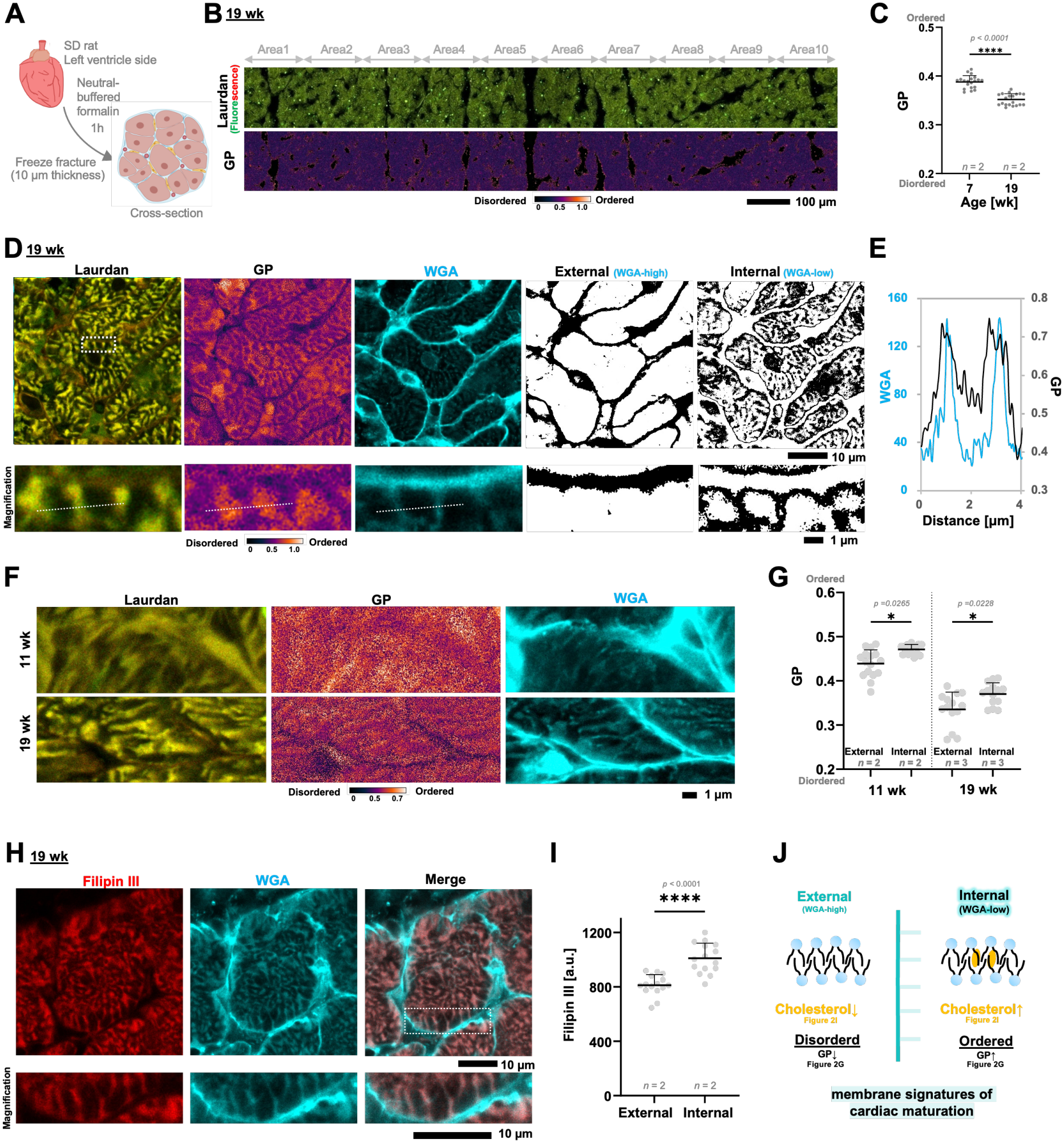
*Ex vivo* imaging of cardiomyocytes confirms the presence of ordered T-tubule membranes supported by cholesterol enrichment. (A) Schematic illustrations of the preparation of cardiac tissue sections from rat hearts. This study focused primarily on the left ventricle. Created with BioRender.com. (B, C) (B) Representative Laurdan fluorescence images and corresponding GP images of mature cardiac tissues acquired using tiled fluorescence scanning. (C) Statistical analysis of GP values reflecting membrane disordering at different maturation stages (11- and 19-week-old SD rats). (D, E) (D) Representative Laurdan fluorescence images, corresponding GP images, and WGA-FITC fluorescence images of mature cardiomyocytes (19-week-old SD rats). Magnified images of the areas outlined by dotted squares are shown in the bottom panels. WGA fluorescence signals were classified into two categories (i.e., high WGA fluorescence intensity corresponding to external membranes and low WGA fluorescence intensity corresponding to internal membranes). (E) Corresponding WGA fluorescence intensity and GP profiles along the dotted lines in (D). (F, G) (F) Representative high-magnification Laurdan and WGA-FITC fluorescence images at different maturation stages (11- and 19-week-old SD rats). (G) Corresponding statistical analysis of GP values in internal and external membranes at different maturation stages. (H, I) (H) Representative filipin III and WGA-FITC fluorescence images and (I) corresponding statistical analysis of fluorescence intensities in internal and external membranes. (J) Schematic summary of the molecular mechanism underlying the distinct membrane-ordering signatures of internal and external membranes. Error bars represent standard deviations, and the number of biological replicates (*n*) is indicated in the graphs. Statistical analyses were performed using an unpaired *t*-test for comparisons between two groups (ns, *p* > 0.05; \**p* < 0.05; \*\**p* < 0.01; \*\*\**p* < 0.001).

Given that cardiac development involves extensive metabolic remodeling^4^ and lipidomic changes,^5^ cholesterol is one of the key biomolecules governing membrane ordering^21^ and plays important roles in maintaining T-tubule integrity.^22-24^ Therefore, we stained mature cardiac tissues (19 weeks of age) with fluorescent filipin III, which localizes to sterols in cellular membranes (**Figure 2H**). The results revealed higher filipin III fluorescence intensity in internal cell membranes exhibiting weak WGA signals (statistical analysis: **Figure 2I**). The internal membrane regions partially overlapped with mitochondria-positive regions (**Figure S2F–H**) and regions positive for Piezo1, a key regulator of T-tubule membrane function^25,26^ (**Figure S2I, J**), suggesting that ordered internal membranes may contribute to the regulation of T-tubule function. We also confirmed the low diffusional mobility of internal membranes using FRAP (**Figure S2K–M**). These findings highlight the potential utility of our cell-wide mapping approach for characterizing spatial heterogeneity in membrane physical properties in cardiac tissues, given the challenges associated with quantitative diffusion measurements using FRAP in three-dimensional tissues.^9^ Collectively, *ex vivo* imaging of cardiac tissues confirms that ordered internal membranes (i.e., T-tubules), supported by cholesterol enrichment, constitute a biophysical hallmark of cardiac maturation (schematic illustration: **Figure 2J**).

### 3. Remodeling of membrane ordering and molecular composition underlies structural disorganization in hypertensive hearts

To identify a biophysical hallmark of cardiac hypertension, we compared membrane ordering in tissue sections from SHRs (hypertrophic) with that in their normotensive genetic controls, Wistar-Kyoto rats (WKY; normal). We first confirmed a characteristic morphological signature of hypertension,^27^ namely, an increase in the cross-sectional area of cardiac fibers (**Figure S3A, B**). **Figure 3A** shows representative Laurdan fluorescence images, corresponding GP images, and WGA fluorescence images of normal and hypertrophic cardiac tissues. Consistent with the observations in Sprague-Dawley (SD) rat tissues (**Figure 2D**), we detected red fluorescence signals in Laurdan images along the external membranes (i.e., regions with high WGA signals) in both normal and hypertensive tissues. We found that hypertrophic hearts exhibited greater differences in GP (i.e., membrane ordering) between internal and external membranes than did their normotensive genetic controls (statistical analysis: **Figure 3B**). We subsequently performed FM4-64 staining, which revealed structurally disorganized T-tubules in hypertensive tissues (**Figure 3C**). Hypertensive tissues exhibited a reduction in T-tubules oriented along the short axis (**Figure 3D**) and an increase in those oriented along the long axis (**Figure 3E**). This cardiomyocyte substructure reverts to an immature phenotype during heart failure,^20^ as confirmed by complementary analyses for isolated cardiomyocytes (**Figure S3C-E**) with their longest and shortest lengths analysis (**Figure S3F**) and fast Fourier transform (FFT) analysis (**Figure S3G, H**). These findings suggest that imbalances in membrane ordering may compromise the stability of internal membranes under hypertensive conditions.

**Figure 3.**
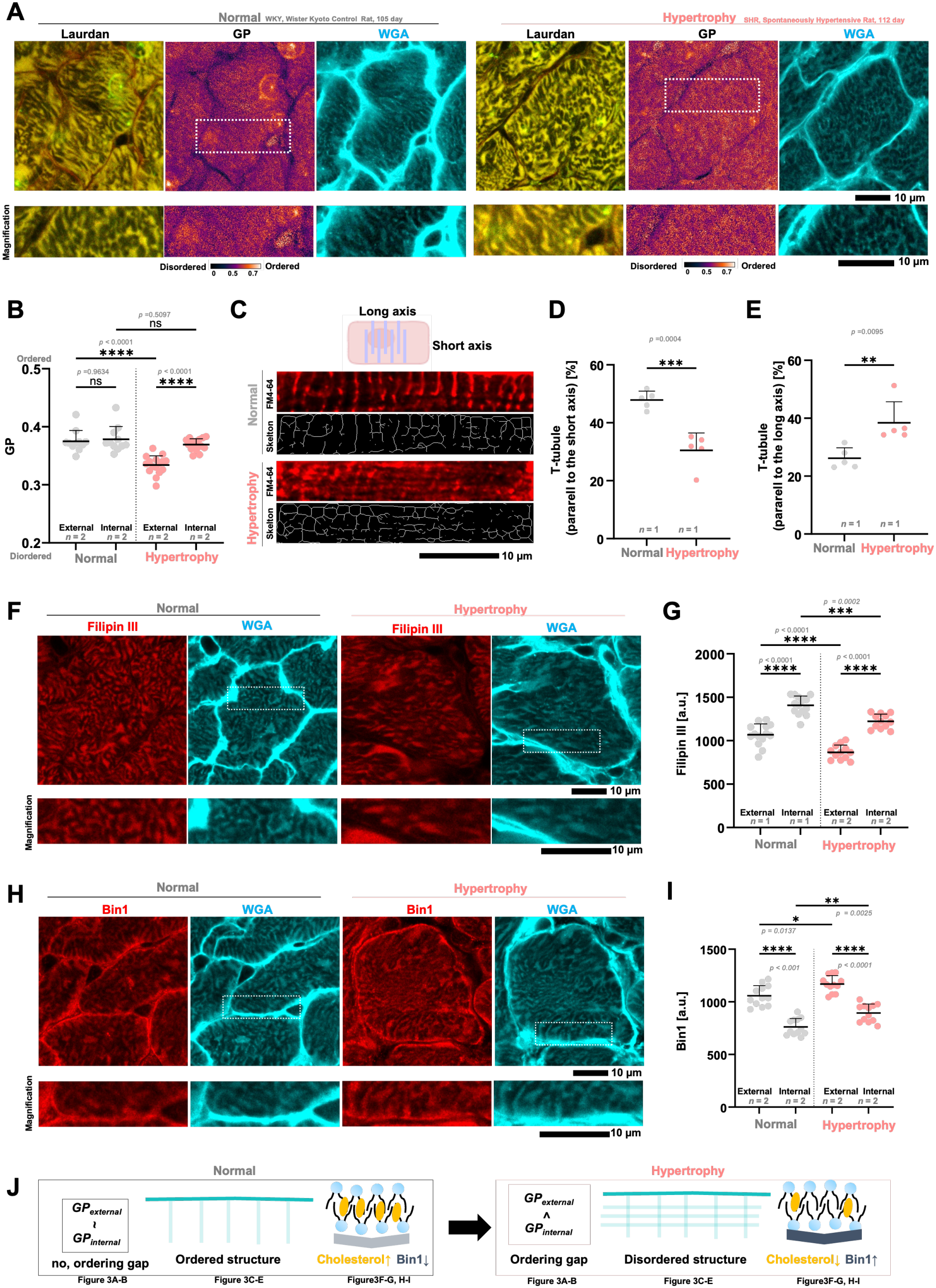
Remodeling of membrane ordering and molecular composition underlies structural disorganization in hypertensive hearts. (A, B) (A) Representative Laurdan fluorescence images, corresponding GP images, and WGA-FITC fluorescence images of 15-week-old WKY rats and 16-week-old SHRs. (B) Corresponding statistical analysis of mean GP values in internal and external membranes of WKY rats and SHRs. (C–E) (C) Representative FM4-64 fluorescence images of isolated cardiomyocytes from15-week-old WKY rats and 16-week-old SHRs, together with skeletonized binary images of T-tubule-like structures in intracellular regions. (D) Statistical analysis of the proportion of T-tubules oriented along the short axis and (E) the long axis relative to the entire T-tubule network within cardiomyocytes. (F, G) (F) Representative filipin III and WGA-FITC fluorescence images of WKY rats (15 weeks of age) and SHRs (16 weeks of age). (G) Corresponding statistical analysis of filipin III fluorescence intensities in internal and external membranes. (H, I) (H) Representative Bin1 fluorescence images of WKY rats (15 weeks of age) and SHRs (16 weeks of age). (I) Corresponding statistical analysis of Bin1 fluorescence intensities in internal and external membranes. (J) Schematic summary of the remodeling of membrane ordering and molecular composition underlying structural disorganization in cardiac hypertrophy models. WGA fluorescence signals were classified into high-intensity signals corresponding to external cell membranes and low-intensity signals corresponding to internal cell membranes. Error bars represent standard deviations, and the number of biological replicates (*n*) is indicated in the graphs. Statistical analyses were performed using an unpaired *t*-test for comparisons between two groups and one-way ANOVA followed by Tukey’s multiple comparison test for comparisons between more than three groups (ns, *p* > 0.05; \**p* < 0.05; \*\**p* < 0.01; \*\*\**p* < 0.001).

We next quantified differences in the abundance of molecular components supporting internal membrane ordering. Consistent with the observations in SD rat tissues (**Figure 2H, I**), filipin III fluorescence intensity was higher in internal membranes than in external membranes in both hypertrophic and normal tissues; however, filipin III fluorescence intensity was significantly reduced in hypertrophic tissues (**Figure 3F**; statistical analysis: **Figure 3G**). We also confirmed a reduction in internal cholesterol storage in hypertrophic tissues (**Figure S3I, J**). Moreover, cholesterol depletion in isolated cardiomyocytes reduced the longest shortest path length of T-tubule fibers (**Figure S3K, L**), suggesting that appropriate cholesterol levels are required to maintain T-tubule integrity.^24^ We subsequently performed immunostaining for bridging integrator 1 (Bin1), which contains the Bin/Amphiphysin/Rvs (BAR) domain that regulates T-tubule membrane formation.^28,29^ The internal membranes (regions with weak WGA signals) of hypertrophic tissues exhibited elevated Bin1 levels compared with those of normal tissues (**Figure 3H**; statistical analysis: **Figure 3I**). Collectively, our findings demonstrate that remodeling of membrane ordering and molecular composition (decreased cholesterol and increased Bin1 levels in internal T-tubule membranes) underlies the structural disorganization of T-tubules in hypertensive hearts (**Figure 3J**).

## DISCUSSION

### 1. Proposed mechanism of internal membrane stabilization in cardiomyocytes by cholesterol enrichment

Cholesterol levels in cardiomyocytes are important for T-tubule membrane invagination during cardiac maturation. Early studies revealed the heterogeneous distribution of cholesterol across membrane compartments of rat cardiomyocytes using freeze-fracture cytochemistry.^21^ Cholesterol enrichment in the internal T-tubule membranes of isolated cardiomyocytes was visualized using filipin III,^22,23^ and cholesterol depletion was shown to compromise T-tubule integrity^24^ (**Figure S3K**,**L**). Our filipin III imaging of cardiac tissues, combined with Laurdan imaging, confirms that T-tubule membrane ordering is supported by cholesterol enrichment (**Figure 2J**). This stabilization of T-tubule membranes was not observed at earlier stages of cardiac maturation (**Figure S2E**), consistent with previous findings demonstrating a homogeneous distribution of cholesterol in neonatal cardiomyocytes.^30^

### 2. Interpretation of the T-tubule state in hypertrophy

Although hypertrophic hearts exhibited internal membrane ordering comparable to that of normal hearts, the difference in membrane fluidity between the external and internal membranes was significantly greater than that in normotensive genetic controls (**Figure 3A, B**). Moreover, despite retaining the characteristic molecular distribution between internal and external membranes (higher cholesterol levels (**Figure 3F, G**) and lower Bin1 levels (Figure 3H, I) in internal membranes relative to external membranes), the internal membranes of hypertrophic hearts exhibited reduced cholesterol and elevated Bin1 levels compared with those of controls. These findings indicate that an imbalance between membrane ordering and molecular composition underlies structural disorganization in hypertensive hearts.

T-tubule membrane integrity is likely to play a regulatory role in the progression of heart disease.^31^ Bednarski et al. reported that reductions in lipolysis and plasma cholesterol levels in SHR models preceded the development of left ventricular hypertrophy.^32^ Cardiac Bin1 mediates T-tubule membrane folding during cardiac maturation and growth.^28,29^ However, conflicting findings regarding the roles of Bin1 have been reported. Bryant et al. reported that Bin1 levels remained unchanged in SHR cardiac tissues,^33^ whereas Liu reported that exogenous cardiac Bin1 (cBIN1) preserves cardiac function.^34^ Taken together, these observations suggest that changes in membrane lipid composition and BIN1 distribution may reflect an adaptive re-organization of the internal membrane system during cardiac remodeling in hypertension.

### 3. Limitations

Although we have discussed the role of cholesterol enrichment in stabilizing T-tubules, lipid diversity is another key molecular determinant of membrane ordering. Liu et al. demonstrated that YAP downregulation activates fatty acid utilization in cardiomyocytes, promoting fatty acid anabolism and phospholipid biosynthesis.^18^ Furthermore, Li et al. reported increased levels of polyunsaturated fatty acids in overloaded hearts.^19^ Matrix-assisted laser desorption/ionization mass spectrometry (MALDI-MS) has also revealed triacylglycerol enrichment in vascular regions of the heart.^35^ Upregulation of unsaturated lipid synthesis contributes to the fluidity of cardiac tissues; however, to the best of our knowledge, even recent advances in atmospheric-pressure MALDI-MS imaging of tissues and cells at a lateral resolution of 1.4 μm^36^ do not permit visualization of individual T-tubule fibers. Moreover, imaging tissues in their dried state is particularly challenging because the absence of water molecules distorts membrane structures. Thus, current limitations in the spatial resolution and sample preparation of MALDI-MS imaging preclude direct validation of lipid enrichment in individual T-tubule membranes.

Determining whether changes in cholesterol levels and lipidomic profiles initiate membrane invagination requires the integration of *in vitro* systems with our microscopy approach. In lipid membrane models, Bin1 enrichment supports T-tubule formation^37^ and induces phosphoinositide clustering, thereby recruiting its downstream partner, dynamin. Using cell line-based overexpression models, Lee successfully demonstrated that Bin1 promotes T-tubule biogenesis in muscle.^38^ Miki et al. demonstrated that estrogen-related receptor gamma promotes cardiac maturation accompanied by T-tubule formation in human induced pluripotent stem cell-derived cardiomyocytes.^39^ However, it remains challenging to fully recapitulate the regularly organized T-tubule network of mature cardiomyocytes in vitro. Although viable myocardial slices are useful *ex vivo* platform for studying cardiac tissue structure and function^40,41^, longitudinal live imaging of T-tubule maturation in thick tissue sections remains technically challenging. Thus, technological advances, such as intravital imaging^42^ combined with Laurdan microscopy, may provide insights into the dynamic changes underlying T-tubule maturation.

### 4. Concluding remarks

We performed membrane-ordering imaging of isolated cells and tissue sections obtained from the left ventricles of rat hearts. We successfully visualized internal fibrous membranes (T-tubules) surrounded by fluid mitochondrial membranes (**Figures 1J** and **S1I**). We also visualized ordered internal membranes in cardiac tissues, supported by localized cholesterol enrichment (**Figure 2J**). Finally, we observed that remodeling of membrane ordering and molecular composition underlies structural disorganization in hypertensive hearts (**Figure 3J**). Collectively, ordered internal T-tubule structures, in conjunction with associated biological markers, can serve as a membrane-level hallmark of cardiac maturation and remodeling in hypertensive hearts. We anticipate that complementary *in vitro* studies will elucidate the physical mechanisms underlying the initiation of membrane tubulation and the progression of hypertrophy, including the contributions of lipid and cholesterol species.

## METHODS

### Key resource table

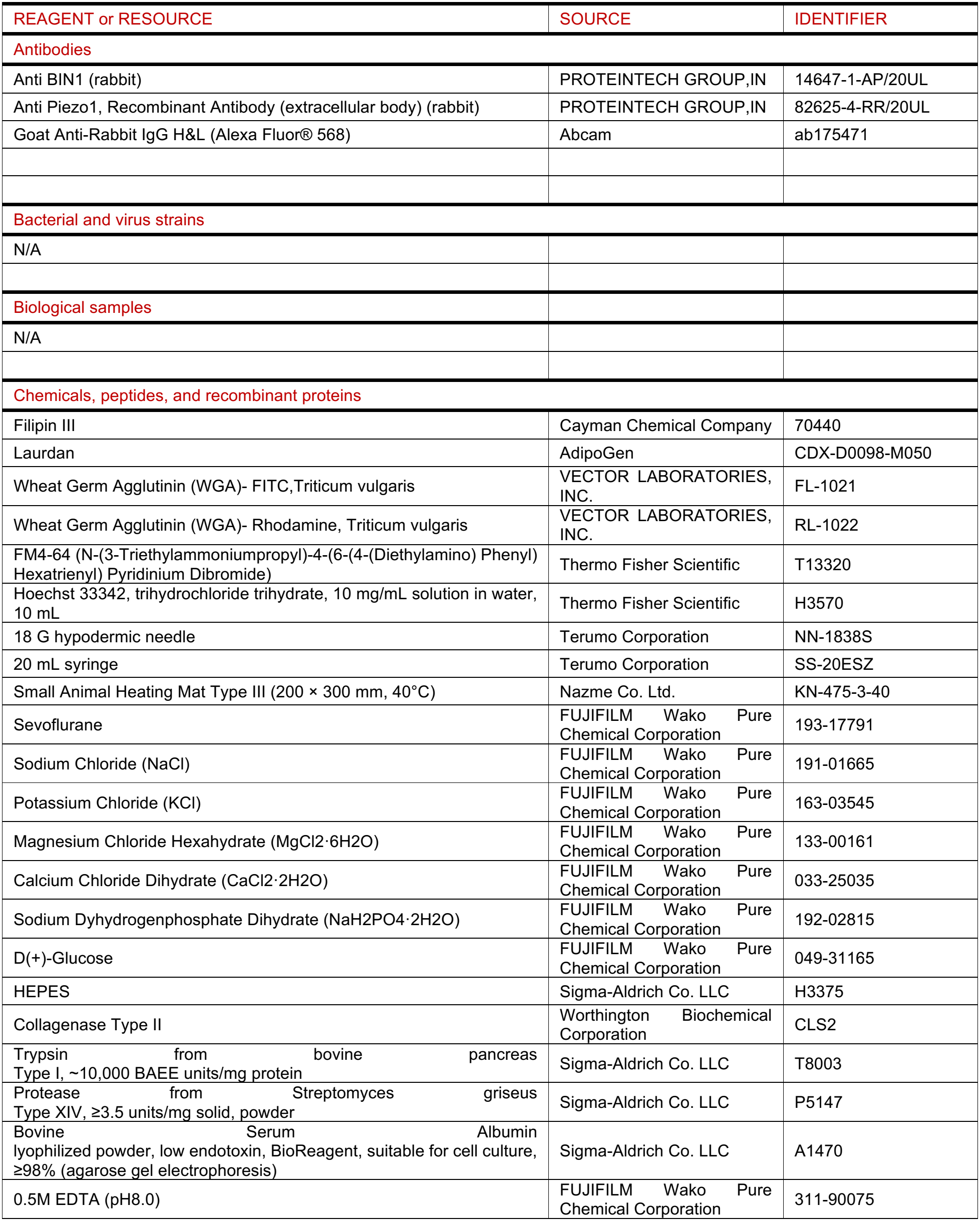
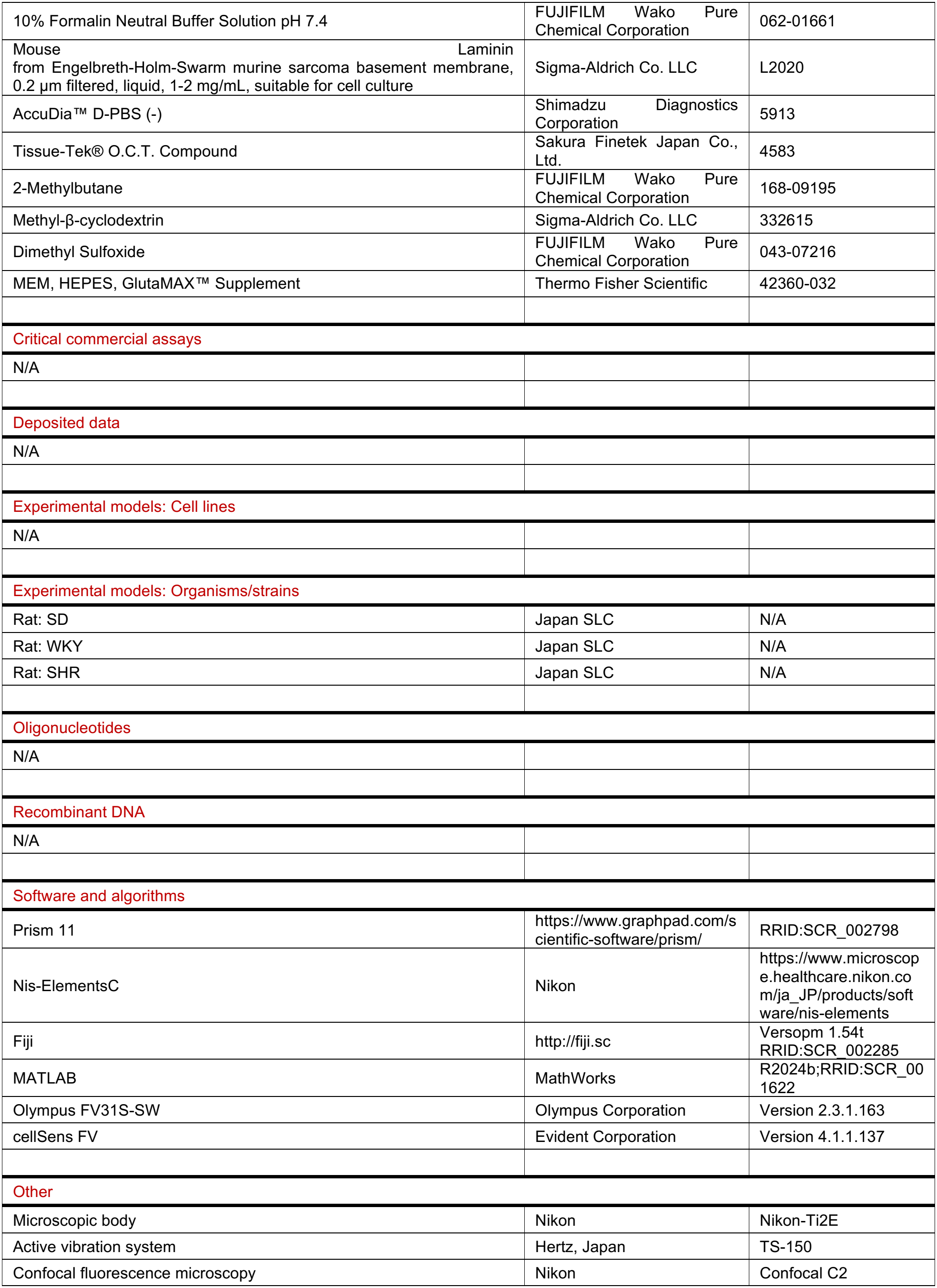
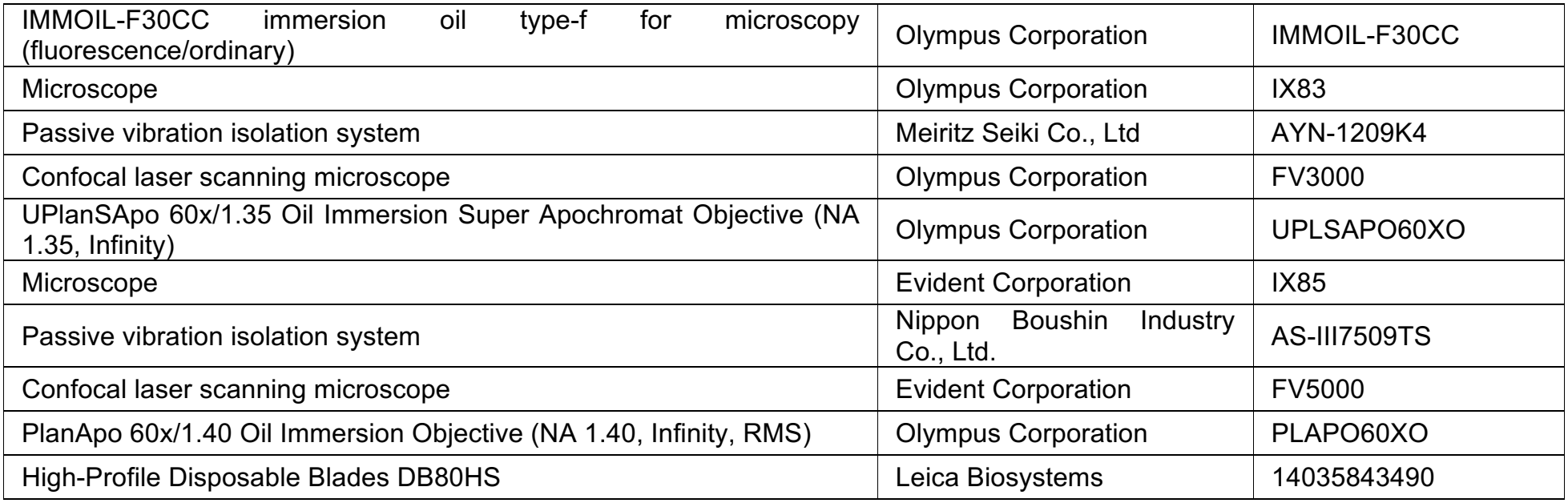

| REAGENT or RESOURCE | SOURCE | IDENTIFIER |
|---|---|---|
| Antibodies |  |  |
| Anti BIN1 (rabbit) | PROTEINTECH GROUP,IN | 14647-1-AP/20UL |
| Anti Piezo1, Recombinant Antibody (extracellular body) (rabbit) | PROTEINTECH GROUP,IN | 82625-4-RR/20UL |
| Goat Anti-Rabbit IgG H&L (Alexa Fluor® 568) | Abcam | ab175471 |
| Bacterial and virus strains |  |  |
| N/A |  |  |
| Biological samples |  |  |
| N/A |  |  |
| Chemicals, peptides, and recombinant proteins |  |  |
| Filipin III | Cayman Chemical Company | 70440 |
| Laurdan | AdipoGen | CDX-D0098-M050 |
| Wheat Germ Agglutinin (WGA)- FITC,Triticum vulgaris | VECTOR LABORATORIES, INC. | FL-1021 |
| Wheat Germ Agglutinin (WGA)- Rhodamine, Triticum vulgaris | VECTOR LABORATORIES, INC. | RL-1022 |
| FM4-64 (N-(3-Triethylammoniumpropyl)-4-(6-(4-(Diethylamino) Phenyl) Hexatrienyl) Pyridinium Dibromide) | Thermo Fisher Scientific | T13320 |
| Hoechst 33342, trihydrochloride trihydrate, 10 mg/mL solution in water, 10 mL | Thermo Fisher Scientific | H3570 |
| 18 G hypodermic needle | Terumo Corporation | NN-1838S |
| 20 mL syringe | Terumo Corporation | SS-20ESZ |
| Small Animal Heating Mat Type III (200 × 300 mm, 40°C) | Nazme Co. Ltd. | KN-475-3-40 |
| Sevoflurane | FUJIFILM Wako Pure Chemical Corporation | 193-17791 |
| Sodium Chloride (NaCl) | FUJIFILM Wako Pure Chemical Corporation | 191-01665 |
| Potassium Chloride (KCl) | FUJIFILM Wako Pure Chemical Corporation | 163-03545 |
| Magnesium Chloride Hexahydrate (MgCl2·6H2O) | FUJIFILM Wako Pure Chemical Corporation | 133-00161 |
| Calcium Chloride Dihydrate (CaCl2·2H2O) | FUJIFILM Wako Pure Chemical Corporation | 033-25035 |
| Sodium Dyhydrogenphosphate Dihydrate (NaH2PO4·2H2O) | FUJIFILM Wako Pure Chemical Corporation | 192-02815 |
| D(+)-Glucose | FUJIFILM Wako Pure Chemical Corporation | 049-31165 |
| HEPES | Sigma-Aldrich Co. LLC | H3375 |
| Collagenase Type II | Worthington Biochemical Corporation | CLS2 |
| Trypsin from bovine pancreas<br>Type I, ~10,000 BAEE units/mg protein | Sigma-Aldrich Co. LLC | T8003 |
| Protease from Streptomyces griseus<br>Type XIV, ≥3.5 units/mg solid, powder | Sigma-Aldrich Co. LLC | P5147 |
| Bovine Serum Albumin<br>lyophilized powder, low endotoxin, BioReagent, suitable for cell culture, ≥98% (agarose gel electrophoresis) | Sigma-Aldrich Co. LLC | A1470 |
| 0.5M EDTA (pH8.0) | FUJIFILM Wako Pure Chemical Corporation | 311-90075 |
| 10% Formalin Neutral Buffer Solution pH 7.4 | FUJIFILM Wako Pure Chemical Corporation | 062-01661 |
| Mouse Laminin<br>from Engelbreth-Holm-Swarm murine sarcoma basement membrane, 0.2 µm filtered, liquid, 1-2 mg/mL, suitable for cell culture | Sigma-Aldrich Co. LLC | L2020 |
| AccuDia™ D-PBS (-) | Shimadzu Diagnostics Corporation | 5913 |
| Tissue-Tek® O.C.T. Compound | Sakura Finetek Japan Co., Ltd. | 4583 |
| 2-Methylbutane | FUJIFILM Wako Pure Chemical Corporation | 168-09195 |
| Methyl-β-cyclodextrin | Sigma-Aldrich Co. LLC | 332615 |
| Dimethyl Sulfoxide | FUJIFILM Wako Pure Chemical Corporation | 043-07216 |
| MEM, HEPES, GlutaMAX™ Supplement | Thermo Fisher Scientific | 42360-032 |
| Critical commercial assays |  |  |
| N/A |  |  |
| Deposited data |  |  |
| N/A |  |  |
| Experimental models: Cell lines |  |  |
| N/A |  |  |
| Experimental models: Organisms/strains |  |  |
| Rat: SD | Japan SLC | N/A |
| Rat: WKY | Japan SLC | N/A |
| Rat: SHR | Japan SLC | N/A |
| Oligonucleotides |  |  |
| N/A |  |  |
| Recombinant DNA |  |  |
| N/A |  |  |
| Software and algorithms |  |  |
| Prism 11 | https://www.graphpad.com/scientific-software/prism/ | RRID:SCR_002798 |
| Nis-ElementsC | Nikon | https://www.microscope.healthcare.nikon.com/ja_JP/products/software/nis-elements |
| Fiji | http://fiji.sc | Versopm 1.54t<br>RRID:SCR_002285 |
| MATLAB | MathWorks | R2024b;RRID:SCR_001622 |
| Olympus FV31S-SW | Olympus Corporation | Version 2.3.1.163 |
| cellSens FV | Evident Corporation | Version 4.1.1.137 |
| Other |  |  |
| Microscopic body | Nikon | Nikon-Ti2E |
| Active vibration system | Hertz, Japan | TS-150 |
| Confocal fluorescence microscopy | Nikon | Confocal C2 |
| IMMOIL-F30CC immersion oil type-f for microscopy (fluorescence/ordinary) | Olympus Corporation | IMMOIL-F30CC |
| Microscope | Olympus Corporation | IX83 |
| Passive vibration isolation system | Meiritz Seiki Co., Ltd | AYN-1209K4 |
| Confocal laser scanning microscope | Olympus Corporation | FV3000 |
| UPlanSApo 60x/1.35 Oil Immersion Super Apochromat Objective (NA 1.35, Infinity) | Olympus Corporation | UPLSAPO60XO |
| Microscope | Evident Corporation | IX85 |
| Passive vibration isolation system | Nippon Boushin Industry Co., Ltd. | AS-III7509TS |
| Confocal laser scanning microscope | Evident Corporation | FV5000 |
| PlanApo 60x/1.40 Oil Immersion Objective (NA 1.40, Infinity, RMS) | Olympus Corporation | PLAPO60XO |
| High-Profile Disposable Blades DB80HS | Leica Biosystems | 14035843490 |

### Materials

Deionized water obtained from a Milli-Q water purification system (Japan Millipore, Tokyo, Japan) was used throughout this study. Unless otherwise stated, all other chemicals were purchased from Wako (Tokyo, Japan) or Life Technologies (Tokyo, Japan) and used without further purification.

### Rat model

Male SD (Slc), WKY, and SHRs were used at the indicated postnatal ages. All rats were purchased from Japan SLC, Inc. All animal experiments were approved by the Institutional Animal Care and Use Committee of the Nagoya Institute of Technology (approval Nos. 2025004 and 2026004) and conducted in accordance with institutional guidelines for animal experimentation.

### Isolation of cardiomyocytes

Ventricular cardiomyocytes were isolated from rat hearts using a previously described Langendorff perfusion-based protocol.^43,44^ Briefly, rats were euthanized by an overdose of sevoflurane (FUJIFILM Wako Pure Chemical Corporation), and their hearts were rapidly excised. An 18-gauge blunt-ended needle (NN-1838S, Terumo Corporation) was inserted into the ascending aorta and secured with a ligature. The hearts were perfused with cell isolation buffer (CIB; 130 mM NaCl, 5.4 mM KCl, 0.50 mM MgCl_2_, 0.33 mM NaH_2_PO_4_, 22 mM glucose, and 25 mM HEPES) supplemented with 0.4 mM ethylenediaminetetraacetic acid to flush out the blood. The hearts were subsequently perfused with an enzyme solution (ES; CIB containing 1 mg/mL collagenase type II, 0.06 mg/mL trypsin, 0.06 mg/mL protease type XIV, and 0.3 mM CaCl_2_). The left ventricles were excised, cut into approximately 5-mm cubes, and gently agitated at 37°C in ES supplemented with 0.7 mM CaCl_2_ and 2 mg/mL bovine serum albumin (Sigma-Aldrich, St. Louis, MO, USA). The cells were collected by centrifugation, resuspended in CIB containing 1.2 mM CaCl_2_ and 2 mg/mL bovine serum albumin, and incubated at 37°C for 10 min. Cells used for Laurdan imaging were fixed in 4% neutral-buffered formalin for 4 min at room temperature and subsequently washed with phosphate-buffered saline, whereas freshly isolated, unfixed cells were used for FM4-64 imaging and FRAP measurements.

### Histology

Excised hearts were frozen in Tissue-Tek O.C.T. compound. Cryosections (10 μm thick) were prepared using a CM1860 cryostat (Leica Biosystems) and fixed in 4% neutral-buffered formalin for 1 h. After fixation, the sections were washed with phosphate-buffered saline. The sections were subjected to Laurdan labeling and fluorescent WGA labeling. Immunostaining for Piezo1 or Bin1 were also performed with fluorescent WGA labeling. The preparations were examined using an inverted confocal microscope.

### Staining

Staining was performed using filipin III (1:20 dilution of a 2 mg/mL DMSO solution, 15 min at room temperature), fluorescently labeled WGA (1:1000 dilution, 30 min at 37°C), and MitoBright LT Green (1:1000 dilution of a 0.1 mg/mL DMSO solution, 15 min at room temperature). The following antibodies were used for immunostaining: anti-Piezo1 (1:1000 dilution) and anti-Bin1 (1:1000 dilution). For Bin1 immunostaining, cardiac tissues were permeabilized with 0.1% Triton X-100 for 3 min at room temperature.

The tissues were subsequently treated with Alexa Fluor 568-conjugated anti-rabbit IgG. Cells or tissue sections were examined using a confocal microscope.

### Laurdan microscopy

To evaluate membrane ordering, we followed well-established staining and analytical protocols.^10,11,13,14,45^ Briefly, dimethyl-6-dodecanoyl-2-naphthylamine (Laurdan; AdipoGen Life Science, California, USA) was used as the membrane fluidity probe and dissolved in DMSO at a concentration of 9 mM. The final probe concentration in RPMI 1640 medium was maintained at 33 μM. Cells were incubated in the medium for 30 min at 37°C and subsequently examined using a confocal microscope (C2-Nikon-Ti2E) equipped with a stage-top incubator maintained at 37°C (STXG-WSKMX-SET, Tokaihit, Japan). A silicone sheet (thickness = 0.1 mm; MMLFX Inc.) was used as a spacer between the glass slide and coverslip, allowing the objective lens to be positioned closer to the sample from the coverslip side. Laser light at a wavelength of 405 nm was introduced through a water-immersion objective (CFI Plan Apochromat VC 60XC WI, NA = 1.20; Nikon, Japan). A combination of two dichroic mirrors (Di02-R405-25×36: 405HP and FF470-Di01-25×36: 470HP; Semrock, USA) and a filter (FF01-533/SP-25: 533SP; Semrock, USA) was used. Fluorescence intensities at wavelengths of 406–470 nm (*I*_*406–470*_) and 470–533 nm (*I*_*470–533*_) were measured using a PMT detector located outside the confocal unit. To evaluate cell membrane ordering, GP values were defined as follows:

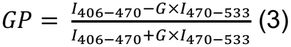

where G is a calibration factor defined as follows:

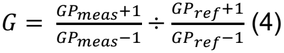

A GPref value of 0.207 was used as the reference GP for Laurdan. G*P*_*meas*_ was obtained by measuring the GP of Laurdan in DMSO (final concentration, 33 μM) with G = 1 in Equation (3). The analyses described above were performed using Fiji software or a custom-written macro in Fiji software.

### FM4-64 labeling, T-tubule imaging, and FRAP analysis

Isolated cardiomyocytes were labeled with 1.4 μg/mL FM4-64 and 4 μg/mL Hoechst 33342 for 5 min at room temperature in the dark and subsequently maintained in nominally Ca^2+^-free Tyrode’s solution. To assess developmental changes in the T-tubule network, whole-cell fluorescence images were acquired using an FV5000 confocal laser-scanning microscope (Evident) equipped with a PlanApo 60× oil-immersion objective (NA = 1.40; Olympus). FRAP measurements of the surface sarcolemma and T-tubule membranes were performed using an FV3000 confocal laser-scanning microscope (Olympus) equipped with a UPlanSApo 60× oil-immersion objective (NA = 1.35; Olympus), following previously described experimental and analytical procedures. Briefly, FRAP was recorded for 120 s, and the recovery data were fitted to a single-exponential recovery model. The recovery time constant was used as an index of the apparent diffusional mobility of FM4-64-associated fluorescence.

### T-tubule orientation analysis

T-tubule images were rotated such that the cardiomyocyte short axis, determined from the sarcomere orientation in the corresponding transmitted-light image, was aligned at 0°. T-tubule structures were segmented, binarized, and skeletonized as previously described.^46^ The local orientation of the skeletonized T-tubule network was analyzed using the OrientationJ plugin in Fiji. T-tubule segments oriented within ±15° of the cardiomyocyte short axis were operationally defined as normally oriented T-tubules. The proportion of normally oriented T-tubules was calculated by dividing the number of skeleton pixels within this angular range by the total number of T-tubule skeleton pixels.

## RESOURCE AVAILABILITY

### Lead contact

Further information and requests for resources, measurement procedures, and data can be directed to the lead contact, Dr. Takahisa Matsuzaki.

### Materials availability

This study did not generate new unique reagents.

### Data and code availability

The data reported in this paper are available upon reasonable request to the corresponding authors. This paper does not report original code.

## ACKNOWLEDGMENTS

The present work was partly supported by the Grants-in-Aid for Scientific Research (B) (26K03293 to TM), Japan science and technology agency (JST) FOREST Program (JPMJFR205N to TM, JPMJFR254T to YU), Samco Foundation, UBE Foundation, JKA Foundation, Sekisui Foundation, Takeda Science Foundation, Uehara Foundation, and Nakatani Foundation for Advancement of Measuring Technologies in Biomedical Engineering. TM would like to thank the Department of Research Promotion, Life-omics Research Division, Nikon Imaging Center, The University of Osaka.

## AUTHOR CONTRIBUTIONS

TM, SN, YN, JT, and YY performed and analyzed the experiments with the technical guidance and expertise of TM, HYY, and YU. TM and YU wrote the draft. TM, YU reviewed the manuscript, conceived the study, designed the experiments, and obtained funding.

### DECLARATION OF GENERATIVE AI AND AI-ASSISTED TECHNOLOGIES IN THE WRITING PROCESS

During the preparation of this work, the authors used Grammarly to help correct grammatical errors. After using this tool, the authors reviewed and edited the content as needed, and used a professional English editing service (Textcheck inc.) and take full responsibility for the content of the publication.

### SUPPLEMENTAL INFORMATION

Document S1. Supplemental methods and Figures S1–S3

