## Supplemental files for "Spatial Organization of T-Tubule Membrane Order Marks Cardiac Maturation and Remodeling in Hypertensive Hearts"

[1]Department of Applied Physics, Graduate School of Engineering, The University of Osaka, Suita, Osaka, Japan.
[2]Division of Precision Engineering and Applied Physics, Center for Future Innovation, Graduate School of Engineering, The University of Osaka, Suita, Osaka, Japan.
[3]Department of Electrical and Mechanical Engineering, Graduate School of Engineering, Nagoya Institute of Technology, Nagoya, Japan.
[4]Lead contact

*Corresponding Authors
Takahisa Matsuzaki: matsuzaki@ap.eng.osaka-u.ac.jp
Yoshihiro Ujihara: ujihara.yoshihiro@nitech.ac.jp

### Supporting Figures

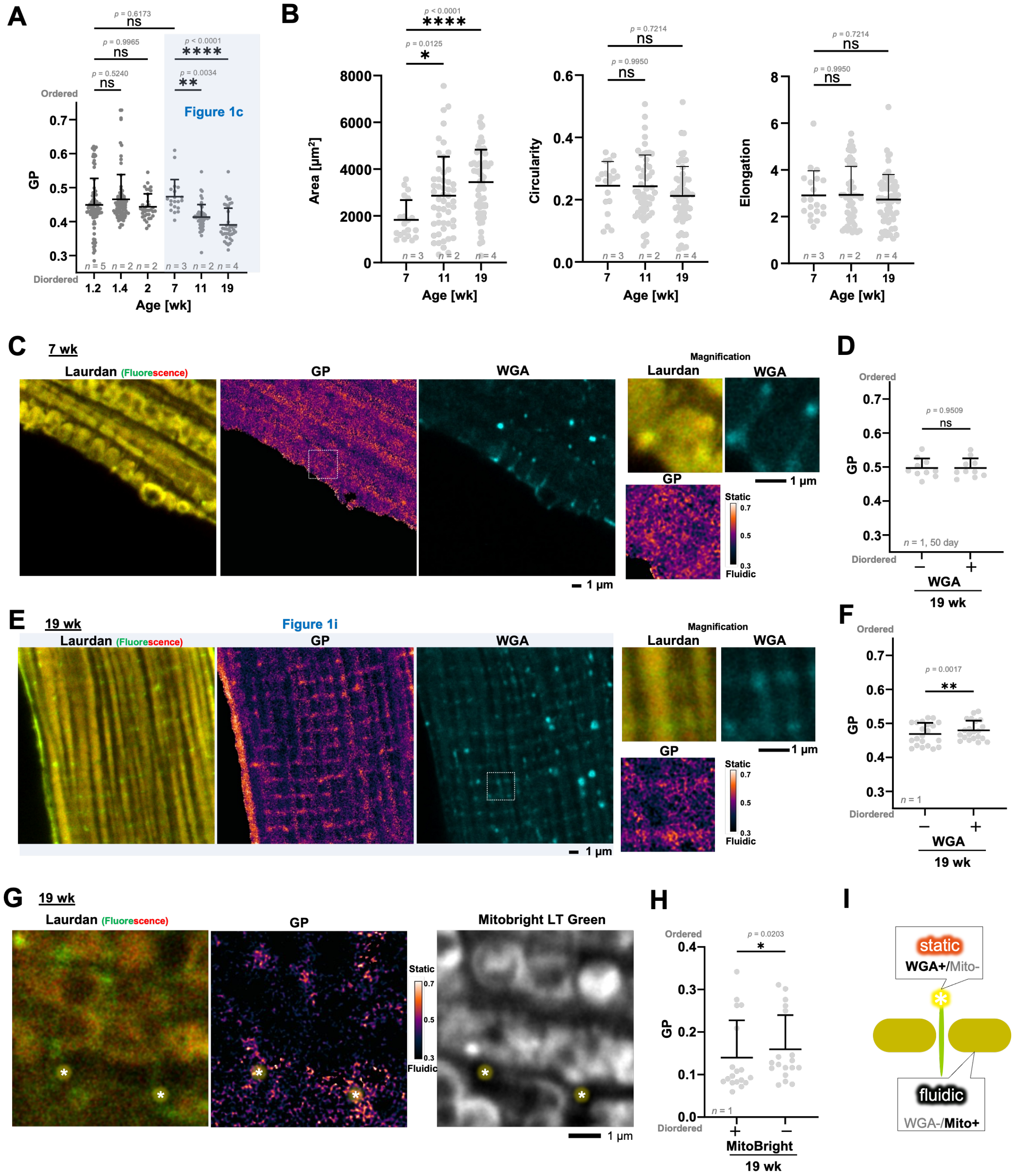


**Figure S1. Additional evidence of T-tubule membrane ordering as a hallmark of cardiac maturation (supporting Figure 1).**

(A) Statistical analysis of mean GP values in isolated cardiomyocytes across an extended range of maturation stages. The maturation stages presented in **Figure 1C** are indicated in blue.

(B) Statistical analysis of morphological parameters (area, circularity, and elongation) derived from GP fluorescence images at different maturation stages.

(C, D) (C) Representative Laurdan fluorescence images, corresponding GP images, and WGA-FITC fluorescence images of cardiomyocytes from 7-week-old SD rats and (D) statistical analysis of GP values in WGA-negative and WGA-positive regions.

(E, F) (E) Representative Laurdan fluorescence images, corresponding GP images, and WGA-FITC fluorescence images of mature cardiomyocytes from 19-week-old SD rats and (F) statistical analysis of GP values in WGA-negative and WGA-positive regions.

(G) Laurdan fluorescence images, corresponding GP images, and simultaneously acquired MitoBright LT Green fluorescence images of mature cardiomyocytes from 19-week-old SD rats.

(H) Statistical analysis of mean GP values in MitoBright LT Green-positive and MitoBright LT Green-negative regions.

(I) Schematic illustration of fibrous T-tubule membranes and non-fibrous structures within isolated mature cardiomyocytes. WGA-positive/mitochondria-negative regions exhibit ordered fibrous membranes. In contrast, non-fibrous, mitochondria-positive membranes exhibit relatively disordered membrane.

Error bars represent standard deviations, and the number of biological replicates ($n$) is indicated in the graphs. Statistical analyses were performed using an unpaired $t$-test for comparisons between two groups and one-way ANOVA followed by Tukey’s multiple comparison test for comparisons between more than three groups (ns, $p > 0.05$; $*p < 0.05$; $**p < 0.01$; $***p < 0.001$).

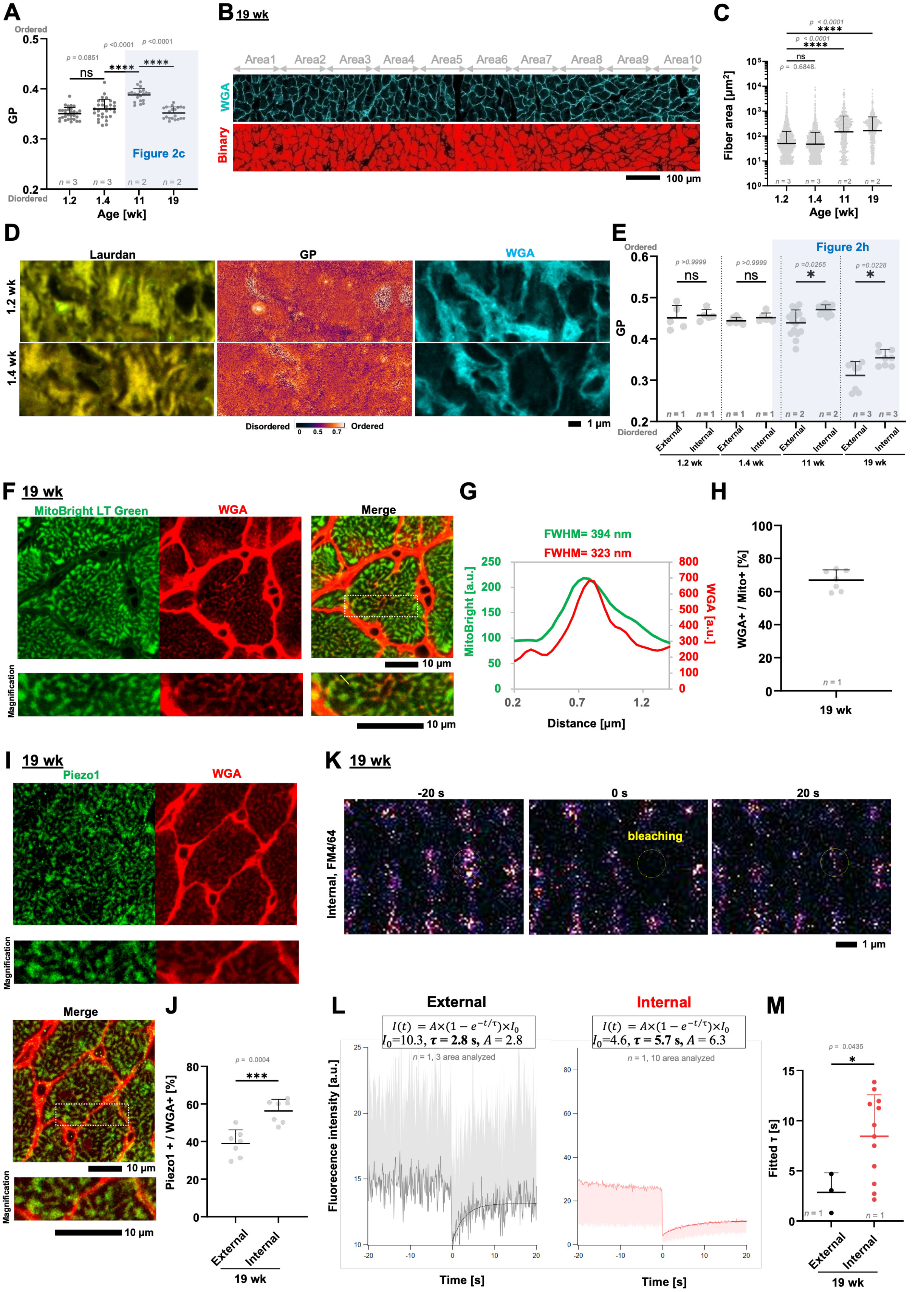


A
Ordered
GP
0.5
0.4
0.3
0.2
Diordered
p = 0.0851
ns
p <0.0001
****
p <0.0001
****
Figure 2c
n = 3
n = 3
n = 2
n = 2
1.2
1.4
11
19
Age [wk]
B 19 wk
Area1
Area2
Area3
Area4
Area5
Area6
Area7
Area8
Area9
Area10
WGA
Binary
100 µm
C
p < 0.0001
****
p < 0.0001
****
ns
p = 0.6848
Fiber area [µm²]
$10^5$
$10^4$
$10^3$
$10^2$
$10^1$
$10^0$
n = 3
n = 3
n =2
n = 2
1.2
1.4
11
19
Age [wk]
D
Laurdan
GP
WGA
1.2 wk
1.4 wk
Disordered
0
0.5
0.7
Ordered
1 µm
E
Ordered
GP
0.6
0.5
0.4
0.3
0.2
Diordered
Figure 2h
p >0.9999
ns
p >0.9999
ns
p =0.0265
*
p =0.0228
*
n = 1
n = 1
n = 1
n = 1
n = 2
n = 2
n = 3
n = 3
External
Internal
External
Internal
External
Internal
External
Internal
1.2 wk
1.4 wk
11 wk
19 wk
F 19 wk
MitoBright LT Green
WGA
Merge
10 µm
Magnification
10 µm
G
FWHM= 394 nm
FWHM= 323 nm
MitoBright [a.u.]
250
200
150
100
50
0
WGA [a.u.]
800
700
600
500
400
300
200
100
0
0.2
0.7
1.2
Distance [µm]
H
WGA+ / Mito+ [%]
100
80
60
40
20
0
n = 1
19 wk
I 19 wk
Piezo1
WGA
Magnification
Merge
10 µm
Magnification
10 µm
J
Piezo1 + / WGA+ [%]
80
60
40
20
0
p = 0.0004
***
External
Internal
19 wk
K 19 wk
-20 s
0 s
20 s
Internal, FM4/64
bleaching
1 µm
L
External
$I(t) = A \times (1 - e^{-t/\tau}) \times I_0$
$I_0$=10.3, **$\tau$ = 2.8 s,** $A$ = 2.8
n = 1, 3 area analyzed
Fluorecence intensity [a.u.]
25
20
15
10
-20
-10
0
10
20
Time [s]
Internal
$I(t) = A \times (1 - e^{-t/\tau}) \times I_0$
$I_0$=4.6, **$\tau$ = 5.7 s,** $A$ = 6.3
n = 1, 10 area analyzed
80
60
40
20
0
-20
-10
0
10
20
Time [s]
M
p = 0.0435
*
Fitted τ [s]
15
10
5
0
n = 1
n = 1
External
Internal
19 wk

**Figure S2. Additional evidence from *ex vivo* imaging of cardiac tissues demonstrating the presence of ordered internal membranes (supporting Figure 2).**

(A) Statistical analysis of mean GP values across an extended range of maturation stages. The maturation stages presented in **Figure 2C** are indicated in blue.

(B, C) (B) Morphological analysis of cardiac tissue fibers labeled with WGA-FITC. The bottom panels show regions with low WGA fluorescence intensity, used to identify the internal regions of cardiac fibers. (C) Statistical analysis of the cross-sectional areas of cardiac fibers at different maturation stages (1.2-, 1.4-, 11-, and 19-week-old SD rats).

(D, E) (D) Representative Laurdan fluorescence images, corresponding GP images, and WGA-FITC fluorescence images at earlier maturation stages (1.2- and 1.4-week-old SD rats). (E) Statistical analysis of mean GP values in internal and external membranes at earlier maturation stages (days 9 and 10). The data presented in **Figure 2H** are indicated in blue.

(F–H) (F) Representative MitoBright LT Green and WGA fluorescence images and corresponding merged fluorescence images of mature cardiac tissues from 19-week-old SD rats. The bottom panels show magnified images of the areas outlined by dotted squares. (G) Fluorescence intensity profiles along the dotted lines in (F). The full width at half maximum was determined by Gaussian fitting. (H) Proportion of WGA-positive regions overlapping with MitoBright LT Green-positive regions. MitoBright LT Green-positive regions encompass approximately 70% of the WGA-positive T-tubule-like structures.

(I, J) (I) Representative fluorescence images of Piezo1 immunostaining combined with WGA-FITC labeling and corresponding merged images. The bottom panels show magnified images of the areas outlined by dotted squares. (J) Statistical analysis of the proportion of Piezo1-positive regions in the external and internal membranes of mature cardiomyocytes (day 133).

(K–M) (K) Representative time series of FRAP images of FM4-64-stained isolated cardiomyocytes (day 133). The photobleached region is outlined by a yellow dotted circle (diameter, $\varphi \approx 1$ μm). (L) Time courses of fluorescence recovery in external and internal membranes. Photobleaching was performed for approximately 700 ms at $t = 0$ s. Shaded regions represent standard deviations across multiple FRAP experiments. The mean fluorescence recovery time ($\tau$) is indicated in the graphs. The conventional fitting equation was used:

$$I(t) = A \times \{1-\exp(-t / \tau)\} \times I_0$$

where $I(t)$ is the fluorescence intensity as a function of time ($t$), $A$ is the maximum intensity after photobleaching, and $I_0$ is the mean intensity before photobleaching. (M) Statistical analysis of $\tau$ for internal and external membranes. FM4-64 fluorescence images clearly revealed intracellular fibrous structures, which were defined as internal regions.

Error bars represent standard deviations, and the number of biological replicates ($n$) is indicated in the graphs. Statistical analyses were performed using an unpaired $t$-test for comparisons between two groups and one-way ANOVA followed by Tukey’s multiple comparison test for comparisons between more than three groups (ns, $p > 0.05$; $*p < 0.05$; $**p < 0.01$; $***p < 0.001$).

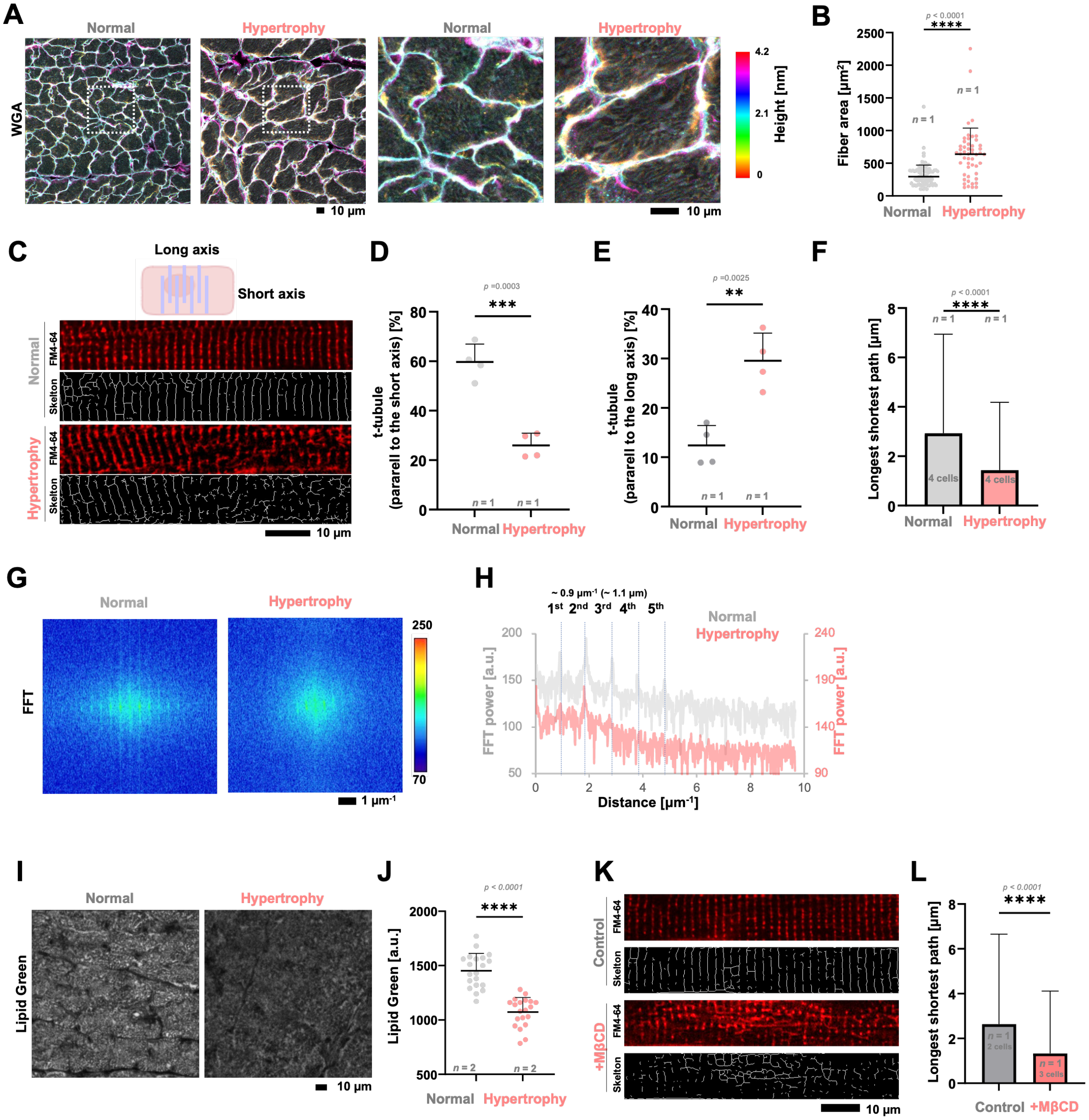



**Figure S3. Additional evidence that remodeling of membrane ordering and molecular composition underlies structural disorganization in hypertensive hearts (supporting Figure 3).**

(A, B) (A) Height-coded WGA-FITC fluorescence images of normal cardiac tissues from WKY rats (15 weeks old) and hypertrophic cardiac tissues from SHRs (16 weeks old). Confocal Z-stack images were acquired, with each optical section at a different height assigned a distinct color. (B) Corresponding statistical analysis of cardiac fiber areas in WKY and SHR tissues.

(C–H) (C) Representative FM4-64 fluorescence images of isolated cardiomyocytes from control SD rats (19-week-old weeks of age) and SHR (29-week-old), together with skeletonized binary images of T-tubule-like structures in intracellular regions. (D) Statistical analysis of the proportion of T-tubules oriented along the short axis and (E) the long axis relative to the entire T-tubule network within cardiomyocytes. (F) Statistical analysis of the longest shortest path length in normal and hypertrophic models (G) FFT images derived from the fluorescence images presented in (C). (H) FFT power spectra for SD rats and SHRs.

Representative first, second, third, and fourth peaks are indicated by dotted lines, corresponding to a spatial frequency of 0.9 $\mu m^{-1}$ (spatial period of 1.1 μm).

(I, J) (I) Representative Lipid Green fluorescence images of lipid droplets in normal cardiac tissues from WKY rats (15 weeks of age) and hypertrophic cardiac tissues from SHRs (16 weeks of age). (J) Corresponding Lipid Green fluorescence intensities in cardiac tissues.

(K, L) (K) Representative FM4-64 fluorescence images of isolated cardiomyocytes without (12-week-old SD rats) and with (9-week-old SD rats) methyl-β-cyclodextrin treatment (MβCD; 300 μM for 2 h), together with skeletonized binary images of T-tubule-like structures in intracellular regions. (L) Corresponding statistical analysis of the longest shortest path length.

Error bars represent standard deviations, and the number of biological replicates ($n$) is indicated in the graphs. Statistical analyses were performed using an unpaired $t$-test for comparisons between two groups (ns, $p > 0.05$; $*p < 0.05$; $**p < 0.01$; $***p < 0.001$).
